# Functional variation of error and value signals across frontal dorsomedial and cingulate cortex

**DOI:** 10.64898/2026.12.18.775257

**Authors:** Benjamin W. Corrigan, Amirsaman Sajad, Steven P. Errington, Pranavan Thirunavukkarasu, Amir M. Mousavi-Harris, Jeffrey D. Schall

## Abstract

Intelligent agents adapt behavior after errors. Major theories of cognitive control focus on the role of the cingulate cortex in medial frontal cortex (MFC) based on functional imaging findings and its presumed contribution to the Error-Related Negativity (ERN), an event-related potential indexing errors and cost. Other research in humans and macaques has indicated a role for the dorsomedial supplementary motor complex. To assess the functional circuitry underlying detection of action errors and evaluating the cost of the error, we used linear electrode arrays to sample neuronal discharges across 4 MFC regions—the dorsomedial supplementary eye field (SEF) with 8B/9m plus the dorsal and ventral banks of midcingulate cortex (dCC and vCC)—in two macaque monkeys performing a saccade stop-signal task with asymmetric reward alternation. Neurons signaling action errors were found in each area but were over twice as common, ∼50 ms earlier, and exhibited significantly greater discriminability between error and correct trials in SEF than CC regions. A significant proportion of error neurons in SEF but not in dCC, vCC or 8B/9m, were modulated by the cost of the error. These findings motivate a major theoretical update of models of cognitive control.

## Introduction

The capacity to detect action errors is foundational for cognitive control of behavior, and evaluating the significance of these errors helps direct this control. Investigations of the neural mechanisms of error monitoring accelerated following the discovery of the error-related negativity (ERN), an event-related EEG potential that occurs after action errors (Falkenstein et al., 1991; Gehring et al., 1993) and scales with their significance(Hajcak et al., 2005). Initially, biophysical sources of the ERN were surmised to be in medial frontal cortex (MFC), including the supplementary motor area (SMA) and anterior cingulate cortex (CC) (Gehring et al., 1993), but subsequent electrical field source localization attributed the ERN to a single source in CC (Dehaene et al., 1994).

Accordingly, the error monitoring literature has been dominated by a CC-centric view. The ERN is commonly considered a unitary index of error monitoring (Botvinick et al., 2001; Falkenstein et al., 1991; Gehring et al., 1993; Holroyd & Coles, 2002), and prevailing theories of the neural mechanisms of performance monitoring are centered around the neurobiology of CC (Alexander & Brown, 2011, 2019; Kolling et al., 2016; Shenhav et al., 2016). This perspective is further reinforced by evidence implicating CC in the representation of action values and the evaluation of action outcomes (Hayden & Platt, 2010; Kennerley et al., 2006; Matsumoto et al., 2007).

Mounting evidence, however, points to the importance of the supplementary motor complex (SMC) in error monitoring (Fu et al., 2019; Sajad et al., 2019; Sarafyazd & Jazayeri, 2019; Stuphorn et al., 2000). Neurophysiological recordings in humans and macaque monkeys have shown that both cingulate cortex (Fu et al., 2019; Ito et al., 2003) and supplementary motor regions (Fu et al., 2019), including the supplementary eye field (SEF) (Sajad et al., 2019;

Stuphorn et al., 2000), have neurons that respond rapidly to errors and may contribute to the generation of the ERN. Furthermore, the dorsal surface of MFC, which includes SEF and rostrally adjacent dorsomedial frontal areas 8B and medial 9 (8B/9m), as well as the dorsal and ventral banks of the cingulate sulcus (dCC and vCC), are geometrically oriented to influence the ERN (**Fig. 1A**) (Fu et al., 2019; Ullsperger et al., 2014). While interconnected, these regions have distinct anatomical architectures and input-output relationships (Rapan et al., 2021, 2026).

**Figure 1.**
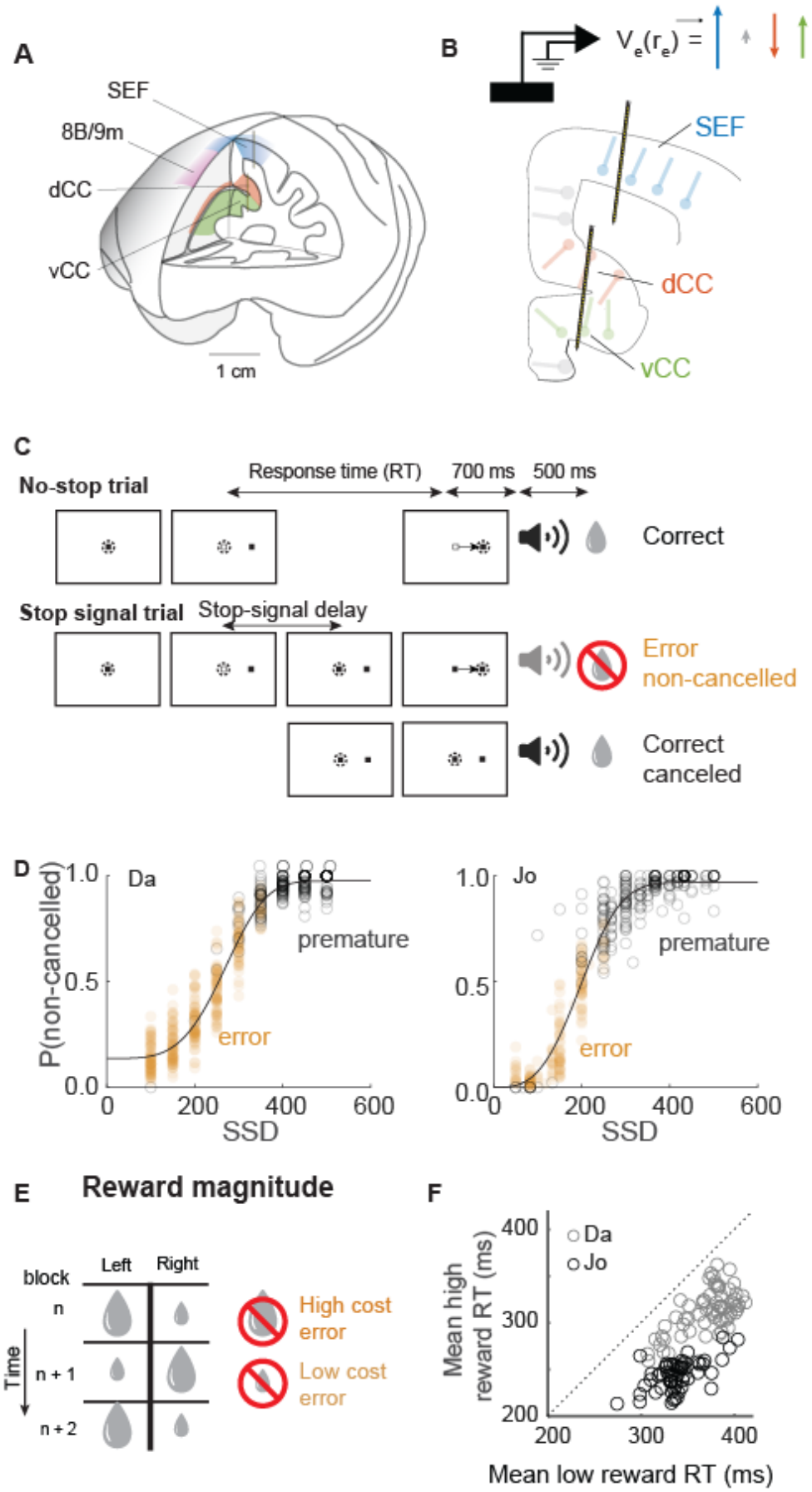
Experimental motivation and design. **A**) Locations in macaque medial frontal lobe of supplementary eye fields (SEF), area 8B/9m, dorsal cingulate cortex (dCC), and ventral cingulate cortex (vCC). **B**) A coronal section of medial frontal lobe portrays orientation of electrical dipoles in SEF, dCC, and vCC. The gray dipoles are in preSMA. The sign and magnitude of the respective contributions of each dipole to the voltage measured over this brain region is indicated schematically. **C**) Monkeys fixated centrally until the fixation spot extinguished and a target appeared on the left or right. On trials with no stop signal, reward was earned for shifting gaze to the target. On some trials, target presentation was followed by reappearance of the fixation spot and reward was earned for canceling the saccade. **D**) Probability of Non-Cancelled responses increased with stop signal delay, but the probability that the stop signal was seen (action error) decreased (yellow datapoints indicate that at least 50% of trials are error trials, otherwise the percentage was lower). **E**) Reward volume was larger on one side than the other (ranging 2-5x across sessions; constant within a session), and the assignment alternated after random blocks of 8-31 trials. **F**) Monkeys responded faster to high relative to low reward values.

Despite the growing evidence for the involvement of SMC, it remains unclear how error monitoring is functionally organized across MFC, both in terms of the relative prominence of error signals and their sensitivity to error consequences. General conclusions about the functional specialization and relative contributions of these areas remain limited by four shortcomings. First, error neurons have not consistently been localized to distinguish between the dorsal and ventral banks of the cingulate sulcus (**Fig. S1**). This is important given the opposing geometrical orientations of these structures and their potential impact on surface potentials (Fu et al., 2019; Herrera et al., 2023). Second, differences observed across previous studies could arise from differences in subjects and task demands. Third, quantitative comparisons across areas are complicated by unintended biases in neuronal sampling. Fourth, the sensitivity of neuronal error signals to differences in error cost has not been systematically compared across these MFC regions.

Here, we address these limitations by systematically sampling neuronal activity using linear electrode arrays in dorsomedial areas SEF and 8B/9m and the dorsal (dCC) and ventral (vCC) banks of midcingulate cortex in two macaque monkeys performing a saccade countermanding (stop-signal) task. By altering the value of trials, we examined not only the prevalence, timing, and strength of error signals across these regions but also their sensitivity to the cost of errors, a key feature of error monitoring indexed by the ERN (Hajcak et al., 2005; Maruo et al., 2016). Our results reveal more prominent error signaling in dorsomedial frontal cortex, with earlier error signaling and particularly pronounced value sensitivity among error-signaling neurons in SEF. These findings demonstrate functional specialization of error monitoring across MFC and challenge the presumed centrality of CC in the detection and evaluation of action errors.

## Results

### Countermanding Task and behavior

Neural spiking was sampled from SEF, area 8B/9m, dCC, and vCC of two macaque monkeys (Da, Jo) performing a saccade countermanding task (**Fig. 1C**). Fluid reward was earned for shifting gaze to a peripheral target (No-stop-signal trials; 60-70% of trials) unless a stop signal appeared after a variable stop-signal delay (SSD) (30-40% of trials). Stop-signal trials had three outcomes: On Canceled trials the initially instructed saccade was withheld (∼50%), On Error Non-Canceled trials (NC_error_) trials a saccade was elicited despite the presentation of the stop-signal (response time (RT) > SSD, 20-30%; **Fig. S2A-C**). On premature Non-Canceled (NC_premature_) trials the saccade preceded the scheduled stop-signal (RT < SSD, 20-30%) in which case no stop-signal appeared (**Fig. S2D**). No-stop-signal trials and Canceled trials were followed, after a fixed interval, by a delayed positive feedback tone followed by another fixed interval before fluid reward. Both NC_error_ and NC_premature_ Non-Canceled trials were followed by a negative feedback tone and no fluid reward. If monkeys shifted gaze from the target before the feedback tone and fluid delivery intervals elapsed, the intertrial interval was prolonged. Here, we describe neural activity on NC_error_ trials in which the subject has generated an error saccade despite the stop-signal.

Behavior of both monkeys respected the established task metrics (Hanes & Schall, 1995; Verbruggen et al., 2019): Across all sessions, response time on NC (Jo: mean ± SEM = 262 ± 2 ms; Da: 312 ± 3 ms) trials were significantly faster than No-stop trials (Jo: 293 ± 2 ms; Da: 359 ± 3 ms; **Fig. S2E**) and NC trials were more likely for longer SSDs, with larger proportion of NC_error_ trials for earlier SSDs (**Fig. 1D**). We manipulated the value of each trial by delivering larger fluid reward volume for No-stop-signal and Canceled trials to one side. The direction-value association switched across blocks on a variable ratio schedule (8-31 trials) (**Fig. 1E**). RT to the high-value target (280 ± 4 ms) was significantly shorter than that for the low-value target (356 ± 3 ms) (**Fig. 1F S2F**) (paired-t test t(123)= 31.0, *p <* 0.001) and RT adapted rapidly following each block switch. These results indicate the sensitivity of the subjects to reward value.

### Action error signals are more often facilitated than attenuated

Neural spiking was sampled from 2368 (Da 1404, Jo 964) neurons across 158 penetrations in 4 regions: SEF (629; Da 442, Jo 187), 8B/9m (Da 0, Jo 91), dCC (1048; Da 567, Jo 481), and vCC (600; Da 395, Jo 205). Error neurons were identified as those that exhibited a significant difference in firing rate after the saccade on NC_error_ trials compared to correct No-Stop-signal trials not attributable to the stop-signal (see Methods) (**Fig. 2A**). Error neurons exhibited either facilitation or attenuation in response following errors. Facilitated error modulation was significantly more common than attenuated error modulation in SEF (117/191 (61%, 95% CI = 0.539-0.681) exact binomial test, *p =* 0.002) 8B/9m (19/22 (86%, 95% CI = 0.640-0.964), *p =* 0.001) and dCC (96/141 (68%, 95% CI = 0.596-0.755), *p <* 0.001) but not vCC: 36/68 (53%, 95% CI = 0.405-0.650), *p =* 0.716; **Fig. 2B**). Facilitated responses outnumbered attenuated responses in all areas in both monkeys except the vCC of monkey Jo (**Fig. S3A**). As a whole, facilitated error responses were 1.7x (0.635) as common as attenuated responses, and only 8B/9m had a proportion with confidence intervals that did not include this value, suggesting similarity in representations across well sampled areas (although dCC did have a significantly higher proportion of facilitation than vCC: *χ²*(1, 209) = 4.5, *p* = 0.034, φ = 0.147). Below, we characterize the temporal and value-sensitivity characteristics of Error neuron responses in the four brain regions.

**Figure 2.**
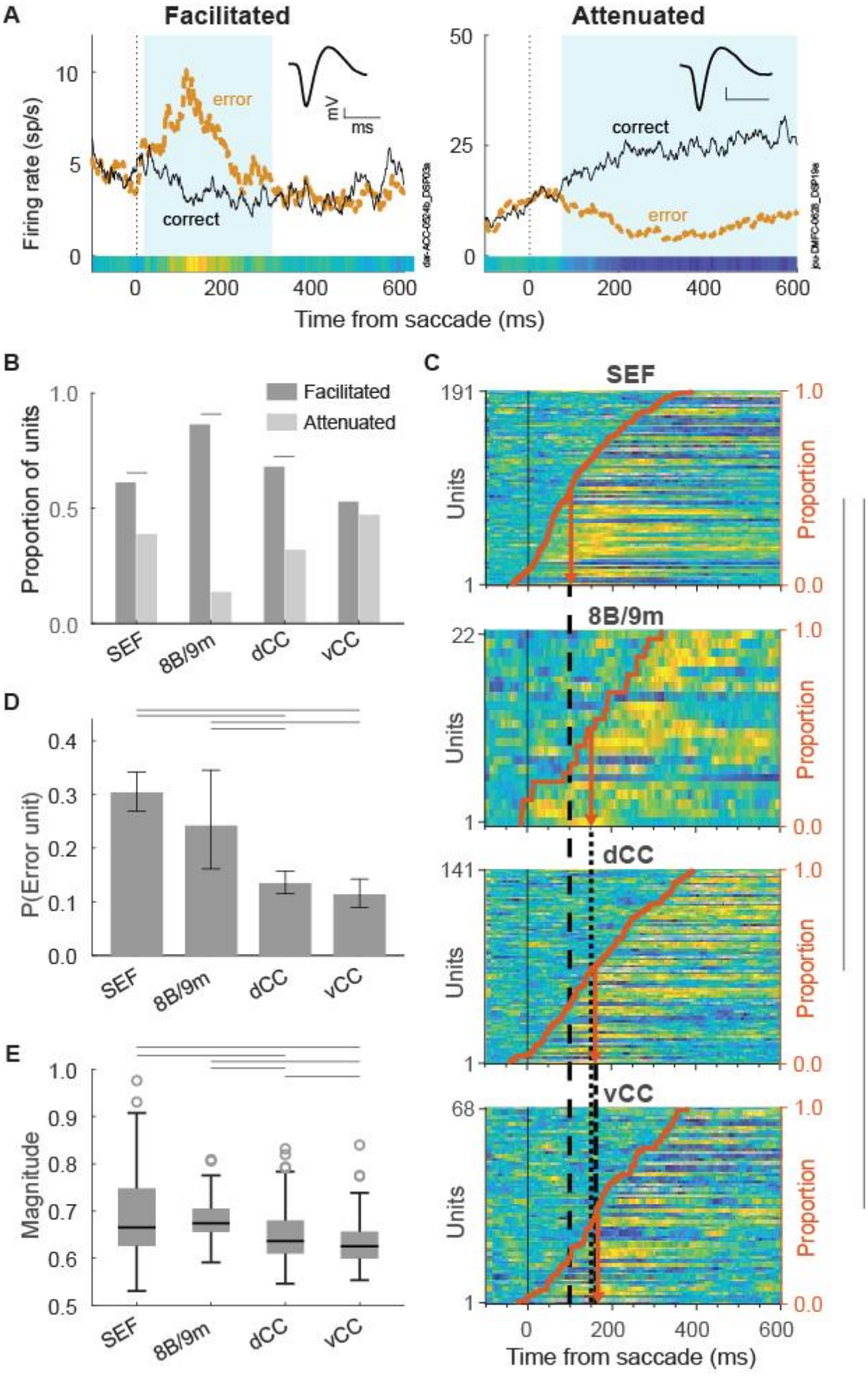
Error-related modulation across MFC. **A**) Spike density aligned on saccade initiation for correct (thin) and error (thick dotted) trials show representative facilitated (left) and attenuated (right) modulations. The difference SDF_error_ – SDF_correct_ was converted to a heat map (bottom). The detected modulation period is indicated by the cyan background. **B**) Proportion of Error units that are facilitated or attenuated by area. Horizontal lines indicate a within area significant difference where *p* < 0.05. **C**) Raster plots of difference functions for error-related neurons in each area were sorted by when the modulation began. Superimposed is the cumulative density of onset times for each area with the median shown as a solid vertical line and extended to lower plots with a black dashed line. Significant differences in onsets are indicated by vertical lines connecting the areas to the right of the plots at *p* < 0.05. **D**) Proportion of units modulated after errors in each area. Error bars indicate 95% confidence intervals, and horizontal lines indicate a significant difference in proportion between groups at *p <* 0.05 (see **Fig. S3**). **E**) Strength of error-related modulation in each area calculated by receiver operating characteristic. Horizontal lines indicate a significant difference in magnitude between groups at *p <* 0.05 (see **Fig. S3F**).

### Error signals are most prevalent, earliest and strongest in dorsomedial frontal cortex

Error signals differed across areas. First, the prevalence of Error neurons significantly varied across the four areas (*χ²*(3, 2368) = 101.0, *p <* 0.001, φ = 0.207). Error neurons were more prevalent in each of the dorsomedial regions (SEF: 191/629 = 0.304; 8B/9m: 22/91 = 0.242) than either CC region (dCC: 141/1048 = 0.135; vCC: 68/600 = 0.113; SEF vs dCC: *χ²*(1, 1677) = 70.8, *p <* 0.001, φ = 0.206; SEF vs vCC: *χ²*(1, 1229) = 66.9, *p <* 0.001, φ = 0.233; 8B/9m vs dCC: *χ²*(1, 1139) = 7.8, *p =* 0.005, φ = 0.083; 8B/9m vs vCC: *χ²*(1, 691) = 11.5, *p* < 0.001, φ = 0.129; **Fig 2C&D, S4**). Prevalence did not differ between the two dorsomedial areas (*χ²*(1, 720) = 1.5, *p =* 0.227, φ = 0.045) nor between the two CC regions (*χ²*(1, 1648) = 1.5, *p =* 0.213, φ = 0.031; **Fig 2D, S3A-D**). The SEF vs. CC results were observed in both monkeys, but in monkey Jo, SEF had significantly more error units than 8B/9m (**Fig S3A-D**).

Second, errors were signaled at significantly different times across areas (Kruskal-Wallis H(3, *N* = 422) = 23.6, *p <* 0.001), with earliest in the SEF (median (IQR) = 101 (144) ms), significantly earlier than dCC (161 (165) ms, *z* = 4.0, *p <* 0.001, *r* = 0.219, *N* = 332) and vCC (166 (155) ms, *z* = 4.0, *p* < 0.001, *r* = 0.247, *N* = 259), but not distinguishable from 8B/9m (152 (152) ms, *z* = 1.26, *p =* 0.206, *r* = 0.087, *N* = 213; **Fig. 2C, S3E**). Error modulation onset was not significantly different between dCC, vCC, and area 8B/9m. While trends were seen in both monkeys, SEF onsets did not significantly precede dCC onsets in monkey Da.

Third, error modulation was of significantly different magnitude across areas as indexed by the receiver operating characteristic derived from discharge rates of error and correct trials (Kruskal-Wallis *H*(3, *N* = 422) = 37.2, *p <* 0.001). SEF had higher values (median (IQR) = 0.66 (0.12)) than both dCC (0.64 (0.07), *z* = 4.1, *p <* 0.001, *r* = 0.226, *N* = 332) and vCC (0.62 (0.06), *z* = 4.8, *p <* 0.001, *r* = 0.301, *N* = 259) but not significantly differing from 8B/9m (0.67 (0.05), *z* = 0.56, *p =* 0.572, *r* = 0.039, *N* = 213; **Fig. 2E, S3F**). 8B/9m had higher values than both CC regions as well (dCC: *z* = 3.0, *p =* 0.002, *r* = 0.238, *N* = 163; vCC: *z* = 4.0, *p <* 0.001, *r* = 0.426, *N* = 90). dCC signaled errors stronger than vCC (z = 2.17, *p =* 0.030, *r* = 0.150, *N* = 209), but this was the only trend that was not significant for the monkeys individually (**Fig. S3F**).

Overall, these results demonstrate that error neurons are more prevalent, earlier, and stronger in SEF compared to dCC and vCC, while the cingulate regions had more similarities than differences.

### Error-cost sensitivity is concentrated in SEF

Next, we examined the sensitivity of error neurons to error cost. Both monkeys responded faster to targets associated with higher expected reward, indicating value sensitivity (**Fig. 1F**).

We examined the sensitivity to expected reward value around the time of saccade, by examining the firing rate on correct no-stop trials. Expected reward value (i.e., high or low) was available at target appearance, based on the reward-direction association. Overall, the prevalence of neurons modulated by the expected value varied significantly across areas (*χ²*(3, *N* = 2368) = 41.8, *p <* 0.001, φ = 0.133; **Fig. 3A, S5A-C**) with significantly higher prevalence in SEF (248/629, 39%) than dCC (265/1048, 25%; *χ²*(1, 1677) = 37.0, *p <* 0.001, φ = 0.149) and vCC (158/600, 26%; *χ²*(1, 1229) = 23.8, *p <* 0.001, φ = 0.139), but not 8B/9m (29/91,32%; *χ²*(1, 720) = 1.9, *p* = 0.166, φ = 0.052). Similar to error onsets, value onsets varied with area (Kruskal-Wallis *H*(3, *N* = 700) = 34.0, *p <* 0.001), again with significantly earlier dorsomedial onsets (SEF: (median (IQR) = -78 (297) ms; 8b/9m: (-119 (259) ms) than dCC (45 (419) ms; SEF vs dCC: *z* = 4.6, *p <* 0.001, *r* = 0.201, *N* = 513; 8B/9m: *z* = 2.01, *p* = 0.044, *r* = 0.117, *N* = 294) and vCC (69 (343) ms; SEF vs vCC: *z* = 5.1, *p* < 0.001, *r* = 0.252, *N* = 406; 8B/9m vs vCC: *z* = 2.64, *p* = 0.008, *r* = 0.193, *N* = 187). CC area onsets were not distinguishable (z = 0.67, *p* = 0.505, *r* = 0.032, *N* = 423). SEF onsets were not distinguishable from 8B/9m (z = 0.2, *p =* 0.839, *r* = 0.012, *N* = 277) (**Fig. 3B**) at the current power level.

**Figure 3.**
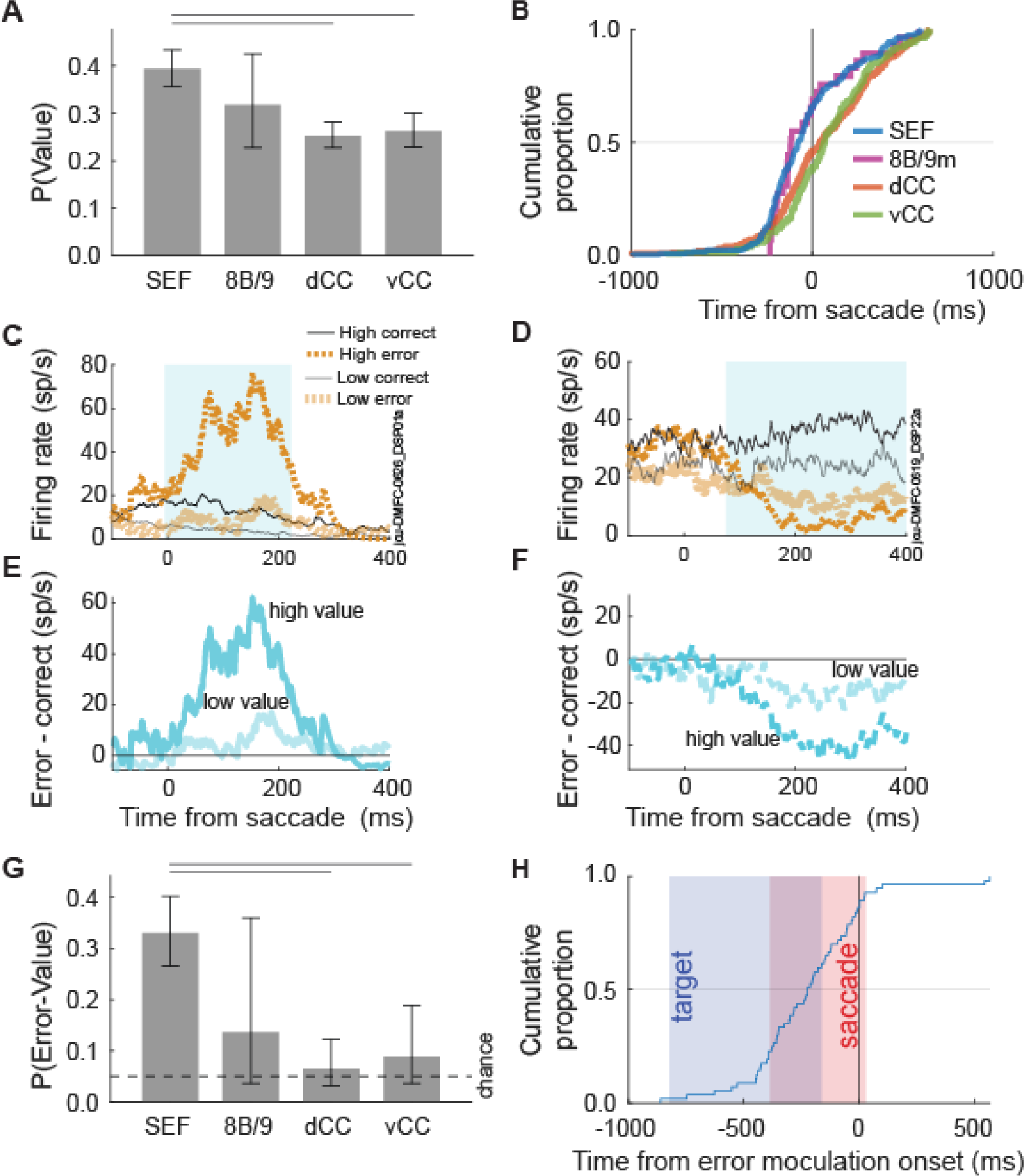
Representation of error and associated value in MFC. **A**) Proportion of units with value representation. Error bars indicate 95% confidence intervals, and horizontal lines indicate a significant difference in proportion between groups at *p <* 0.05. **B**) Onset times of value modulations aligned to saccade onset. **C**) SDFs for an example facilitated Error-Value unit, demonstrating elevated activity for error trials (dashed yellow lines) but a much stronger response for high value trials (dark yellow) than low value trials (light yellow). Note that value-sensitivity (dark vs. light) arises prior to the saccade, while error response (solid vs. dashed) arises after. **D**) SDFs for an example attenuated unit. **E,F**) Difference functions (error SDF – correct SDF) for high value (dark) and low value (light) trials for the unit in **C** and **D** respectively. **G**) Proportion of error units that are Error-Value units. Error bars indicate 95% confidence intervals, and horizontal lines indicate a significant difference in proportion between groups at *p <* 0.05. Chance indicates the expected false discovery rate after correction. **H**) Cumulative distribution of beginning of value-related modulation relative to beginning of error-related modulation in SEF. Intervals when the target appeared and saccade was initiated are indicated. All saccades followed target presentation; the overlap arises from error modulations measured later after errant saccades.

To investigate the sensitivity of error neurons to the cost of errors we examined the co-occurrence of error and value signaling using the following regression model during the error modulation:

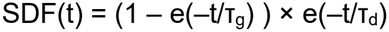

Here, FR is the firing rate sampled during the modulation interval for each neuron. (**Fig. 3C-F**). We identified Error-Value neurons as those modulated by the value of the action. The prevalence of Error-Value neurons varied significantly across areas (*χ²*(3, N=422) = 43.5, *p <* 0.001, φ = 0.321: **Fig 3G**). They were significantly more common in SEF (63/191, 0.330 (95% CI = 0.265-0.402)) than in both CC areas (*χ² p* dCC: 9/141, 0.064 (CI=0.031-0.121) *χ²*(1, 332) = 33.8, *p <* 0.001, φ = 0.319; vCC: 6/68, 0.088 (CI= 0.036-0.189) *χ²*(1, 259) = 15.0, *p <* 0.001, φ = 0.241) but not significantly higher than 8B/9m (3/22, 0.136 (CI= 0.036-0.360) *χ²*(1, 213) = 3.5, *p* = 0.063, φ = 0.127). Only in SEF did the proportion of these neurons significantly surpass the expected false positive rate of α = 0.05 (95% confidence intervals; see Methods). This value-sensitivity arose before the error modulation in 87% (48/55) of SEF Error-Value neurons (e.g., **Fig. 3C&H, S5C&D**).

## Discussion

In unbiased samples of neural spiking, we found error-related facilitation and attenuation in dorsomedial SEF and rostrally adjacent 8B/9m and in both dCC and vCC. Error signals were more than twice as common in SEF as in either CC region, emerged earlier, and exhibited greater discriminability between error and correct trials. Error signals were also more prevalent and stronger in 8B/9m than in either CC region. Furthermore, one-third of the SEF error neurons, a significantly larger proportion than in CC, were sensitive to expected reward value. These findings reveal functional specialization in the representation of action errors and their consequences across MFC.

Although previous neurophysiological studies have documented error-related activity in both SMC and CC (Fu et al., 2019; Ito et al., 2003; Sajad et al., 2019; Sarafyazd & Jazayeri, 2019; Stuphorn et al., 2000), the relative prominence of error signaling across these regions has remained unclear. By systematically sampling neurons across four anatomically distinct regions of MFC under common experimental conditions, we demonstrate that regional differences in error signaling are manifest not only in the timing of these signals (∼60ms earlier in SEF than dCC and vCC) but also the proportion of neurons signaling errors and discriminability of these signals. Notably, the greater prevalence and discriminability of error signals in dorsomedial frontal cortex were not restricted to SEF but extended to the rostrally adjacent area 8B/9m. The convergence of these findings highlights a particularly prominent role for SEF in the detection of action errors. While the relative prominence of error signals across MFC may depend on the nature of the task and its demands on behavioral adaptation, our findings challenge the presumed CC-centric models of performance monitoring and suggest a reconsideration of the supplementary motor complex as an integral component (Alexander & Brown, 2011, 2019; Botvinick et al., 2001; Holroyd & Coles, 2002; Kolling et al., 2016; Shenhav et al., 2016).

Beyond detecting the occurrence of an error, effective behavioral adaptation requires evaluating its significance. Alongside the well-established role of CC in the representation of action values and the evaluation of action outcomes (Hayden & Platt, 2010; Kennerley et al., 2006; Matsumoto et al., 2007; Rushworth et al., 2004), previous work has highlighted the importance of SMC in value-based decision-making (Aquino et al., 2023; Chen & Stuphorn, 2015, 2018; N.-Y. So & Stuphorn, 2010) and reward-related outcome processing (Donahue et al., 2013; N. So & Stuphorn, 2012). However, how value is represented among neurons signaling action errors across MFC has not been systematically examined. While in dCC and vCC a significant proportion of neurons exhibited sensitivity to expected value (**Fig. 3A**), this sensitivity rarely co-occurred with error modulation. In SEF, by contrast, expected value was often represented alongside the error signal. The expected value modulation often preceded error modulation, suggesting that information relevant to evaluating the significance of an error is already available at the earliest stages of error monitoring.

One hypothesis is that SEF and CC participate in different levels of performance monitoring (Sarafyazd and Jazayeri, 2019; Fu et al., 2023). SEF, given its direct anatomical connectivity with oculomotor and premotor structures (Huerta & Kaas, 1990; Luppino et al., 2003), may be particularly well positioned for rapid error detection and behavioral adjustments over short timescales (Reppert et al., 2023; Sajad et al., 2019; Shichinohe et al., 2009; Stuphorn & Schall, 2006). The prominent co-representation of errors and expected value in SEF further suggests that the significance of an action error may be evaluated at this level of performance monitoring. The action-value functions previously attributed to CC (Alexander & Brown, 2011; Kennerley et al., 2006; Kolling et al., 2016; Matsumoto et al., 2007; Shenhav et al., 2016) can operate as complementary machinery to the error-monitoring machinery in SEF, potentially supporting behavioral adaptation at a more abstract level or over longer timescales (Sarafyazd and Jazayeri, 2019; Fu et al., 2023). In our experimental task, in which higher-level behavioral adjustments in response to individual action errors are not explicitly required, the involvement of SEF may be particularly prominent compared to CC. Therefore, rather than assigning primacy to either region in performance monitoring, this perspective recognizes SEF and CC as important nodes in a distributed performance-monitoring network, each with distinct but complementary functional contributions.

Our findings also have implications for understanding the neural basis of the error-related negativity (ERN). The ERN is sensitive to the cost of errors, with greater negativity on error compared to correct trials when larger reward value is at stake (Hajcak et al., 2005; Maruo et al., 2016). The particularly prominent representation of expected value among error-signaling neurons in SEF highlights the importance of considering the contribution of SMC not only to the generation of the ERN but also to its sensitivity to error significance. Finding four cortical areas with error-related signals invites re-evaluation of the anatomically imprecise attribution of the ERN to anterior cingulate cortex as its primary source (Dehaene et al., 1994) and reveals the multiplicity of potential biophysical sources of the ERN (**Fig. 1B**). If these areas are involved in different levels of performance monitoring, then the ERN—which can potentially be biophysically influenced by activity in SEF (and other areas in the SMC) and CC (dorsal and ventral banks) (Fu et al., 2019; Sajad et al., 2019; Ullsperger et al., 2014)—may not reflect a unitary process, but rather a linear projection of multiple processes with distinct coding properties (**Fig. 1B**). Our results therefore highlight the importance of dissecting the ERN into subcomponents that differentially arise from each individual brain area. The distinct dipole orientations in these areas can guide new forward modeling to provide a more detailed account of the sources of the ERN (Herrera et al., 2023).

Collectively, these results suggest different computational operations within these areas related to performance monitoring. Interrogation of other computational components of performance monitoring will further resolve the contributions of each area (Fu et al., 2019, 2023; Sarafyazd and Jazayeri, 2019; Kirschner & Ullsperger, 2024; Ridderinkhof et al., 2004; Sajad et al., 2019, 2022; Wessel et al., 2012). Clarifying the source and meaning of the ERN will further illuminate the brain basis of human agency.

## Methods

### Experimental Model and Subject Details

#### Nonhuman Primates

Data was collected from two male macaques (Da, *Macaca radiata*, 9.5 kg and Jo, *Macaca mulatta*, 13.8 kg). They were both trained to perform a saccade countermanding task (Hanes & Schall, 1995). All procedures were approved by the Vanderbilt Institutional Animal Care and Use Committee in accordance with the United States Department of Agriculture and Public Health Service Policy on Humane Care and Use of Laboratory Animals.

### Method details

#### Surgical preparation

Surgical details have been previously described by Godlove and colleagues (Godlove et al., 2011). Magnetic resonance imaging (MRI) was used to guide positioning of the chamber, and is described by Thirunavukkarasu and colleagues (Thirunavukkarasu et al., 2026). For monkey Da, the chamber was implanted over both hemispheres, centered on the midline and normal to cortex, 30mm anterior to the interaural line. For monkey Jo, the chamber was implanted over the left hemisphere, -1.2 mm lateral to the midline, normal to the cortex (28° relative to stereotaxic horizontal, 19° relative to stereotaxic vertical), and 33.3 mm anterior to the interaural line.

#### Experimental task

Trials were initiated when monkeys fixated a centrally presented square which subtended 0.34° of visual angle. After a foreperiod ranging from 1000 ms to 1700 ms, the center of the fixation point was extinguished, leaving an open square outlined 1 pixel thick, and a target subtending 1° of visual angle simultaneously appeared centered at ∼10, 12, or 15° (fixed value on a given session) to the left or right of fixation.

The foreperiod was approximately non-aging, randomly sampled from a distribution described by the function: p(t)=e^(-t/k)^ where the probability of selecting a specific foreperiod p(t) is an exponential function with time constant of k. We set k equal to 250 ms and shifted the distribution to fall between 1000 and 1700 ms.

On no-stop trials (Figure 1A top), no further visual stimuli were presented. Monkeys were required to make a saccade to the target within a fixed value of 700 and hold fixation up until the time of reward delivery. After the saccade, an auditory feedback tone was presented after 700ms that reliably indicated whether the trial was to be rewarded or not. On correct trials, juice reward followed 530 ms later.

On stop trials, the center of the fixation point was re-illuminated (constant for each monkey) after a variable delay providing a stop-signal which instructed the monkeys to cancel their impending eye movements and maintain central fixation. If monkeys successfully withheld the eye movement and maintained fixation for a minimum of 1500 ms, they obtained a positive feedback tone and juice reward (canceled). If they failed to inhibit the saccade, they received a negative feedback tone and obtained no reward (error Non-Canceled). If they generated a saccade prior to the scheduled stop-signal time, they still received a negative feedback tone and obtained no reward (premature Non-Canceled). An initial set of SSDs (6 to 15) was selected for each recording session based on the monkey’s previous behavior. The SSDs typically ranged from 50 to 500ms in multiples of screen refresh intervals (60 Hz). We then manipulated SSD using an adaptive staircasing algorithm that adjusted stopping difficulty based on performance. When monkeys failed to inhibit responses, the SSD was decreased by a random step of 1, 2, or 3 increasing the likelihood of success on the next stop trial. Similarly, when monkeys successfully inhibited an eye movement, the next SSD was increased by a random step of 1, 2, or 3 decreasing the future probability of success. This procedure was used to ensure that subjects failed to inhibit action on ∼50% of stop trials overall. Stop trials comprised 30-50% of all trials in each session.

During the asymmetric reward manipulation, one stimulus location was associated with larger magnitudes of juice reward than the other stimulus location. The lower magnitude reward ranged from 20-50% in all recording sessions. The direction-reward association changed reliably upon each block change. Block length was determined by the number of correct trials performed, ranging from 8 to 30 trials per block, randomly selected for each block.

#### Electrode placement

Thirty-two channel linear electrode arrays were used to acquire local field potentials and neural spiking signals (NeuroNexus, channel spacing: 50, 100 or 150 µm; Plexon, channel spacing: 100 150 µm). Recordings targeted supplementary eye fields (SEF) and midcingulate cortex in both dorsal and ventral banks of the cingulate sulcus (dMCC/vMCC) . From monkey Da, cingulate cortex samples were acquired in 47 penetrations located between 26 and 34 mm anterior to the interaural line and 3 to 5 mm lateral to the midline. SEF samples were obtained from 32 penetrations located 27-33 anterior to the interaural line and 2-6 mm lateral to the midline. From monkey Jo, cingulate cortex samples were acquired in 48 penetrations 28 to 33 mm anterior to the interaural line, 4 to 6 mm lateral to the midline. SEF samples were obtained in 24 penetrations 28-37.5 mm anterior to the interaural line, 3-6.5 mm lateral to the midline.

#### Data collection protocol

An identical daily recording protocol across monkeys and sessions was conducted. In each session, the monkey sat in an enclosed primate chair with their head restrained 57 cm from a CRT monitor (NEC MultiSync FE922-BK). The monitor had a refresh rate of 60 Hz, and the screen subtended 37° x 30° of the visual angle. Eye position data was collected at 1 kHz using an EyeLink 1000 infrared eye-tracking system (SR Research, Kanata, Ontario, Canada). Behavioral and neural data was streamed to a single data acquisition system (TDT System 3, Tucker-Davis Technologies, Alachua, FL). Time stamps of trial events, eye position, photodiode signals, and reward solenoid signals were recorded at 2034.5052 Hz.

#### Electrophysiological recordings

Intracortical spiking activity and local field potentials were recorded using 32-channel NeuroNexus acute vector arrays (NeuroNexus, Ann Arbor, MI) and Plexon S-probes (Plexon Inc., Dallas, TX). NeuroNexus arrays featured contact spacings of 50, 100, or 150 μm, while Plexon S-probes utilized either 100 or 150 μm spacing, ensuring unbiased sampling across cortical areas. Both electrode types were housed in custom-fabricated guide tubes constructed from 21-gauge stainless steel hypodermic tubing (Small Parts Inc., Logansport, IN), which were cut to length, deburred, and polished to facilitate penetration through dura mater and allowed smooth entry of the electrode into cortical tissue. All electrode contacts were referenced to their housing guide tube and grounded to the headpost.

Microdrive adapters were fitted to recording chambers with <400 μm tolerance and secured at a fixed radial orientation (Crist Instruments, Hagerstown, MD). Hydraulic microdrives (FHC Inc., Bowdoin, ME) were employed to position the adapters, with pivot points secured via a custom mechanical clamping mechanism. Guide tubes and electrodes remained affixed to the microdrives throughout the recording sessions, ensuring consistent neural sampling from identical locations relative to the chamber across multiple sessions.

Neural signals were acquired through high-input impedance ZIF-clip headstages (ZD32, Tucker-Davis Technologies, Alachua, FL) and digitized via a preamplifier (PZ5, Tucker-Davis Technologies) before transmission to a data acquisition system (TDT System 3, Tucker-Davis Technologies) at 24414.0625Hz. Online signal processing was performed using Synapse software (Tucker-Davis Technologies). Local field potentials were isolated through bandpass filtering (3-300 Hz) with notch filters at 60, 120, and 180 Hz to eliminate line noise. Spiking activity was extracted from broadband signals using bandpass filtering (300-5000 Hz). Single-unit isolation was performed offline using automated spike-sorting algorithms (Kilosort 2) followed by manual curation of sorted units. After sorting, unit stationarity was assessed manually based on firing rates across trials, and periods of signal dropout were excluded from further analyses for that neuron.

#### Quantification and statistical analysis

All analyses were performed using MATLAB 2025b (MathWorks, Natick, MA).

#### SEF vs 8B/9m distinction

We based the division of these areas in monkey Jo on boundaries used to asses visual responses in Thirunavukkarasu et al. (Thirunavukkarasu et al., 2026)

#### Cingulate bank identification

To identify a cingulate sulcus channel, that we used to separate the dorsal and ventral banks, we calculated the spectrolaminar profile (1-150Hz), which had a distinct transition from low frequency power in the lower layers to high frequency power in the upper layers, as well as a very low frequency region between these two patterns (**Fig. S1**). We assigned the channel closest to the middle of this region to be the cingulate sulcus channel, and channels above were assigned to the dorsal bank, and below to the ventral bank. There was frequently a gap in channels with units around this channel on each recording, and an overall decrease in unit presence near our identified sulcus.

#### Error Analysis

To analyse the effects of errors on neural responses in the presence of potential modulations preceding the saccade, or saccade modulations, and to try to control for firing rate differences, we designed a rigorous method for identifying modulation periods and the onset and termination of the period. We matched saccade response times within 10ms for noncancelled error trials and correct no-stop trials for each direction and reward value. This ensured that the reward, direction, and RT of error and correct trials were matched. Using these matched trials, we aligned neural responses to the saccade, and calculated spike density functions (SDFs) for each trial type by convolving the signal with an alpha function to approximate a post-synaptic potential (Eq. 1). The growth time constant (τ_g_) was set to 1ms and the decay constant (τ_d_) set to 20ms.

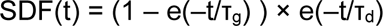

We then calculated the difference between the two SDFs which became our difference function from 1000 ms before saccade onset to 600 ms after onset. To determine when the difference was significant, we used a permutation process with two steps. The first was a permutation test, shuffling the trial labels and calculating 5000 new difference functions, and using the 2.5 and 97.5 quantiles as our thresholds, or two standard deviations, which would then contain 95% of the population. Then for each crossing of the threshold by each permuted difference function, we combined all crossings separated by less than 20ms. We then found the adjacent 1SD crossings (used as the onset and offset for later calculations), and we calculated a scaled area by taking absolute difference between the difference function and the 1SD threshold at each point, dividing it by the value of the 1SD threshold, and summed all results for that crossing. Now, with a distribution of areas for permuted crossings, we found the 95 percentile of areas and used that as a threshold of significance when considering the real difference function and so only crossings that had a scaled area greater than 95% of the permuted difference crossings were flagged as potentially significant. However, we also calculated a confidence metric for this, scoring the proportion of permuted modulations that were also above the threshold that the detected modulation was greater than. This means that a confidence of 0 translates to being at the 95 percentile, and 1 being greater than all permuted modulations. To ensure a fair comparison between brain areas, we used a conservative confidence threshold of .95 (translating to a 99.75 percentile threshold). This allows for analysis of periods when error neural responses are higher or lower than the no-stop neural responses from 50 ms before saccade onset to 400ms after onset. A neuron with at least one significant modulation in this period was considered potentially significant.

To ensure that we were not capturing a response driven by the stop-signal, we identified units that were significantly modulated in the same direction on cancelled trials (Sajad et al., 2022). To do this we ran the difference analysis for cancelled and latency matched no stop trials aligned to the stop signal. However, these responses are not aligned. Therefore, we first estimated the stop-signal reaction time (SSRT) by applying the weighted integration method, under the race model assumption (Logan & Cowan, 1984). Since an error response must start after SSD, and responses that would have occurred after SSRT are generally actually canceled based on the race model, we assumed that the average error saccade onset was halfway between SSD onset and SSRT. Therefore, we shifted the error vs no-stop modulation by half of SSRT. We checked whether there was an overlap between cancelled vs no stop trials. If there was, indicating there was a stop-signal response, we then compared the stop-signal aligned cancelled and error SDFs using the difference analysis, and if there was a significant difference in the same direction, we shifted the error modulation onset to the start of the overlap. This allowed us to include units that were responsive to both the stop-signal and to errors.

Response magnitude analysis was done by calculating the area under the receiver operating characteristic curve (AUC) for firing rates on RT matched no stop and error trials. The firing rates were calculated during the detected modulation period for each error neuron.

#### Value analysis

To determine when the value modulation started, we compared SDFs for RT matched high and low value no-stop trials using the difference function permutation method as mentioned previously. We aligned these to either the saccade, or to the target appearance, and identified modulations that ended after the event of interest.

Regression of value and error was done using effects coded regression including the interaction term on the firing rates of each error neuron during the modulation period for RT-matched error and no-stop trials. We used Benjamini-Hochberg false discovery rate correction for the main effect of value and the interaction as a combined population and then considered any unit that was significant for either as having a selectivity for error and value. We calculated the confidence intervals for the proportion of error units with error modulation using method four from Newcombe (Newcombe, 1998) to compare the proportion against the expected chance proportion of 0.05 due to the use of an α of 0.05.

Due to imperfect mapping of value modulation assessed on correct trials, and the regression run on correct and error trails, we could only compare value onsets to error onsets for the majority of Error value neurons (55/63) that also had detected value modulation periods.

## Data and Code Availability

Code will be uploaded to a repository that will be made public after publication. Data will be shared upon reasonable request.

## Supplemental Information

Please see the Supplemental Material attachment.

## Acknowledgements

The authors thank D. Bonda, Devulapalli, J. Gavenas, J-B. Lucas, and U. Rutishauser for insightful discussions, C.R. Subraveti for technical support on implementing the experimental task and M. Feurtado, M. Maddox, S. Motorny, D. Richardson, M. Schall for animal care and technical support. Data collection was supported by R01-MH55806 (J.D.S.), P30-EY08126 (J.D.S. and D. Calkins), and CIHR Post-Doctoral Fellowship (A.S.). Data analysis was completed with support from Canadian Research Chairs Program (J.D.S), NSERC RGPIN-2022-04592 (J.D.S.), CIHR PG PJT-205829 (J.D.S.), and CIHR Post-Doctoral Fellowship (B.W.C.), and Shanghai Municipal Science and Technology Major Project 2019SHHZDZHX02 (A.S.).

## Author contributions

Conceptualization, A.S. and J.D.S.; formal analysis, A.S., B.W.C., P.T., A.M.; resources, J.D.S. ; data curation, S.E. and A.S.; writing – original draft, A.S., B.W.C.; writing – review & editing, A.S., B.W.C., and J.D.S.; visualization, A.S., B.W.C., and J.D.S.; supervision, J.D.S. & A.S.; project administration, J.D.S., A.S.; funding acquisition, A.S. and J.D.S.

---

**Figure S1.**
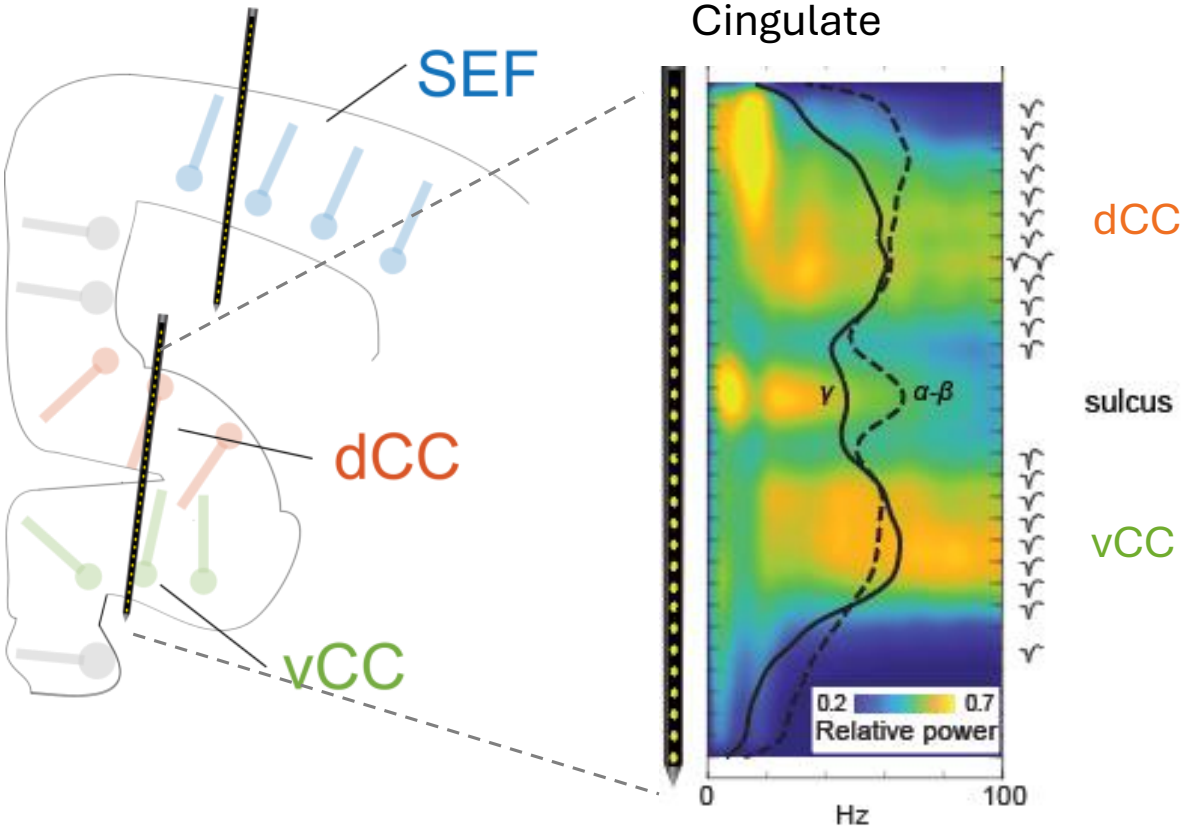
Cortical section of MFC, depicting where we recorded with linear electrodes. We used the spectrolaminar profile recorded along the electrode to identify the sulcus boundary for cingulate recordings. Electrode contacts where the low frequencies had very high power was a signature for a gap in the electrodes detected single units, and further analysis of this feature is forthcoming.

**Figure S2.**
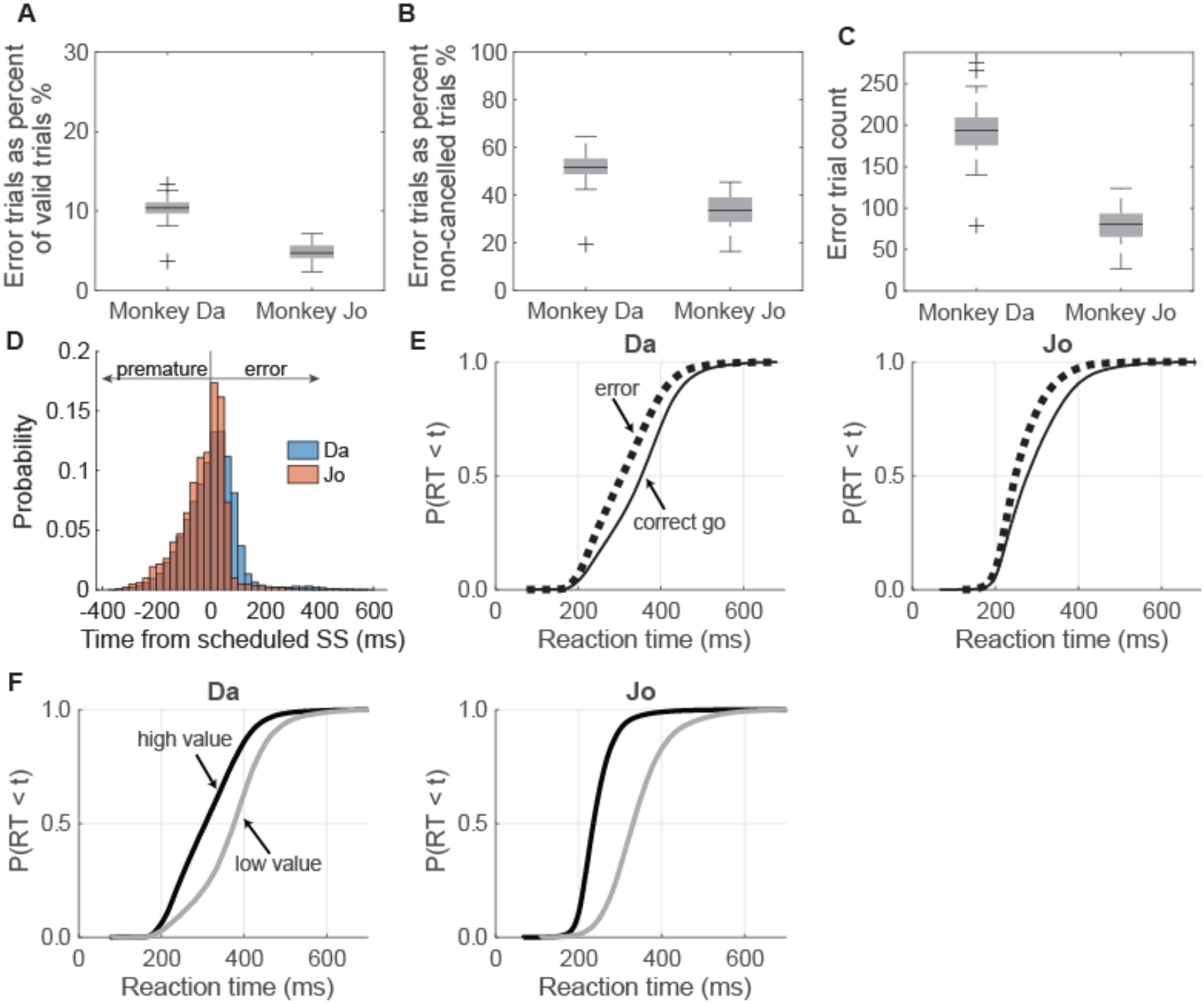
**A**) Percentage of valid trials (where fixation was completed at least until target appeared) that were error trials. **B**) Percentage of noncancelled trials that were error trials where the RT was after the appearance of the stop-signal. **C**) Distribution of error trial counts per session. **D**) Histogram of RTs for Non-Cancelled trials, where premature RTs occurred before the scheduled stop signal (the stop signal was not presented if the gaze left the fixation point) and error RTs are generally only very soon after the stop-signal presentation. **E**) Both monkeys’ behaviour followed the race model, where Non-Cancelled trials are faster than correct trials (Logan & Cowan, 1984). This is demonstrated by CDFs of RTs for correct go and Non-Cancelled (error and premature). **F**) Both monkeys responded more quickly to high value targets as demonstrated by CDFs of RTs for high and low value trials.

**Figure S3.**
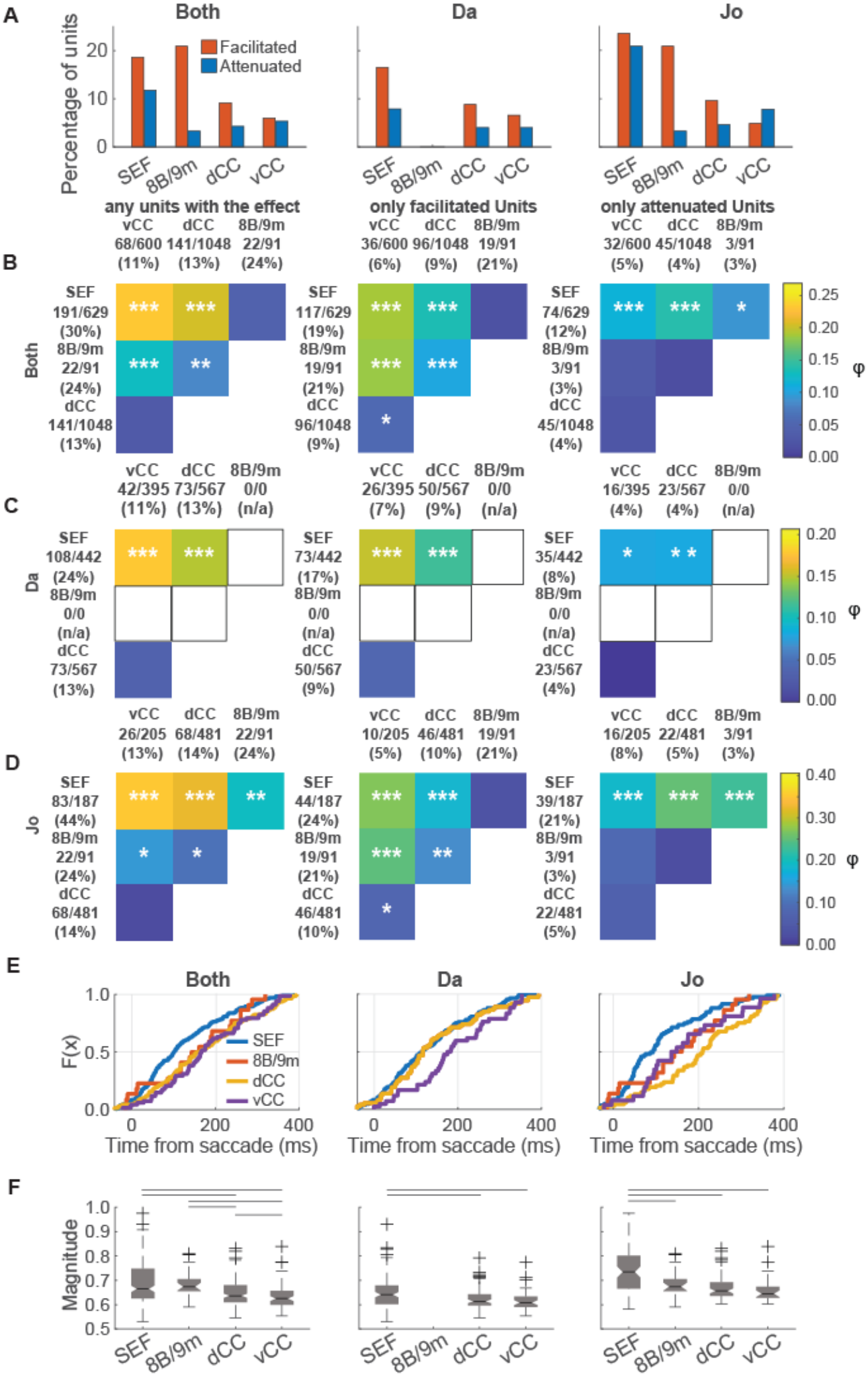
**A**) Percentage of all units in each region that are either facilitated or attenuated by errors. Trends are similar for each money, except that vCC in Jo has equal counts. **B**) Diagrams depicting the comparisons between areas for percentages of all units that are error on the left, facilitated only in the middle and attenuated on the right. Colour indicates the effect size (φ) of the comparison, and asterisks indicates *p* value tests * *p <* 0.05, ** *p <* 0.01, *** *p <* 0.001. **C&D**) Same as B, but for monkey Da (**C**) and Jo (**D**). Trends are similar across monkeys for facilitated and attenuated units. **E**) Error modulation CDF plots for each area for both monkeys combined and individually. Trends are generally similar across monkeys, except that Da SEF onsets are not earlier than dCC onsets. **F**) Distribution of error magnitudes by area for both monkeys on the left, and individually (centre, Da, right Jo). While the results seem to be driven largely by monkey Jo, Da magnitudes are trending in the same direction, particularly SEF (mean 0.64 (SD 0.08) vs dCC (0.61 (0.06); z(158) = 1.93, *p =* 0.053, *r* = 0.15).

**Figure S4.**
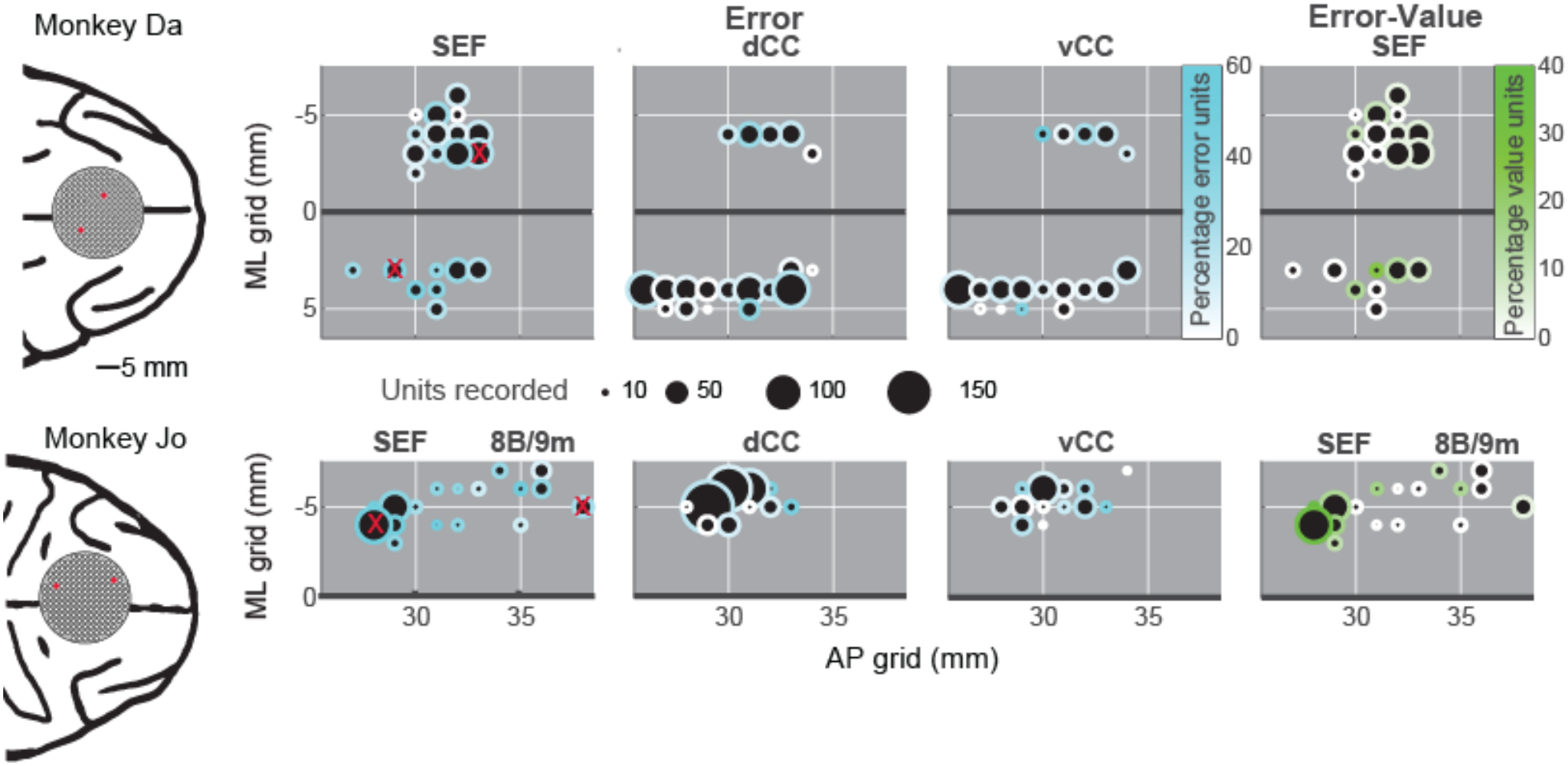
Distribution of modulated units across both hemispheres in Da (top) and rostro-caudally in Jo (bottom). Error-related neurons were found throughout SEF as well as in rostrally adjacent area 8B/9m and over a broader anterior-posterior range in dCC and vCC. Neural samples were obtained in both hemispheres in monkey Da and in dorsomedial cortex rostral to SEF in monkey Jo. Error-related neurons were found in both hemispheres. In Da they were less common in the right hemisphere (129/903 14%) than left hemisphere (94/501 19%) (*χ²*(1, 1404) = 4.8, *p* = 0.028, φ = 0.059). However, in SEF they were more common in the right (50/141 35%) than left (58/301 19%) (*χ²*(1, 470) = 13.6, *p <* 0.001, φ = 0.179). Although sampling in dCC was denser in the right hemisphere, the incidence of error-related neurons in the right (44/446 10%) was not significantly different than that in the left hemisphere (8/53 15%) (*χ²*(1, 499) = 1.4, *p =* 0.238, φ = 0.053). The incidence of error-related neurons in right vCC (35/316 11%) was significantly lower than that in the left (28/147 19%) (*χ²*(1, 463) = 5.4, *p =* 0.020, φ = 0.108). A systematic hemispheric asymmetry is unlikely given the ratios change based on area being compared. Additionally, in Jo SEF there is a higher proportion of error-related neurons in the left (44%) than in either hemisphere in Da. In Jo, error neurons were significantly more common in SEF (83/187 44%) than in 8B/9m (22/91 24%) (*χ²*(1, 278) = 10.6, *p =* 0.001, φ = 0.196). Similarly, error-related neurons with value modulation were significantly more common in SEF (42/83 51%) than in 8B/9m (3/22 14%) (*χ²*(1, 105) = 9.7, *p =* 0.002, φ = 0.304) (**Fig 3D**). Within SEF, dCC, and vCC we found no rostro-caudal variation in error neuron incidence.

**Figure S5.**
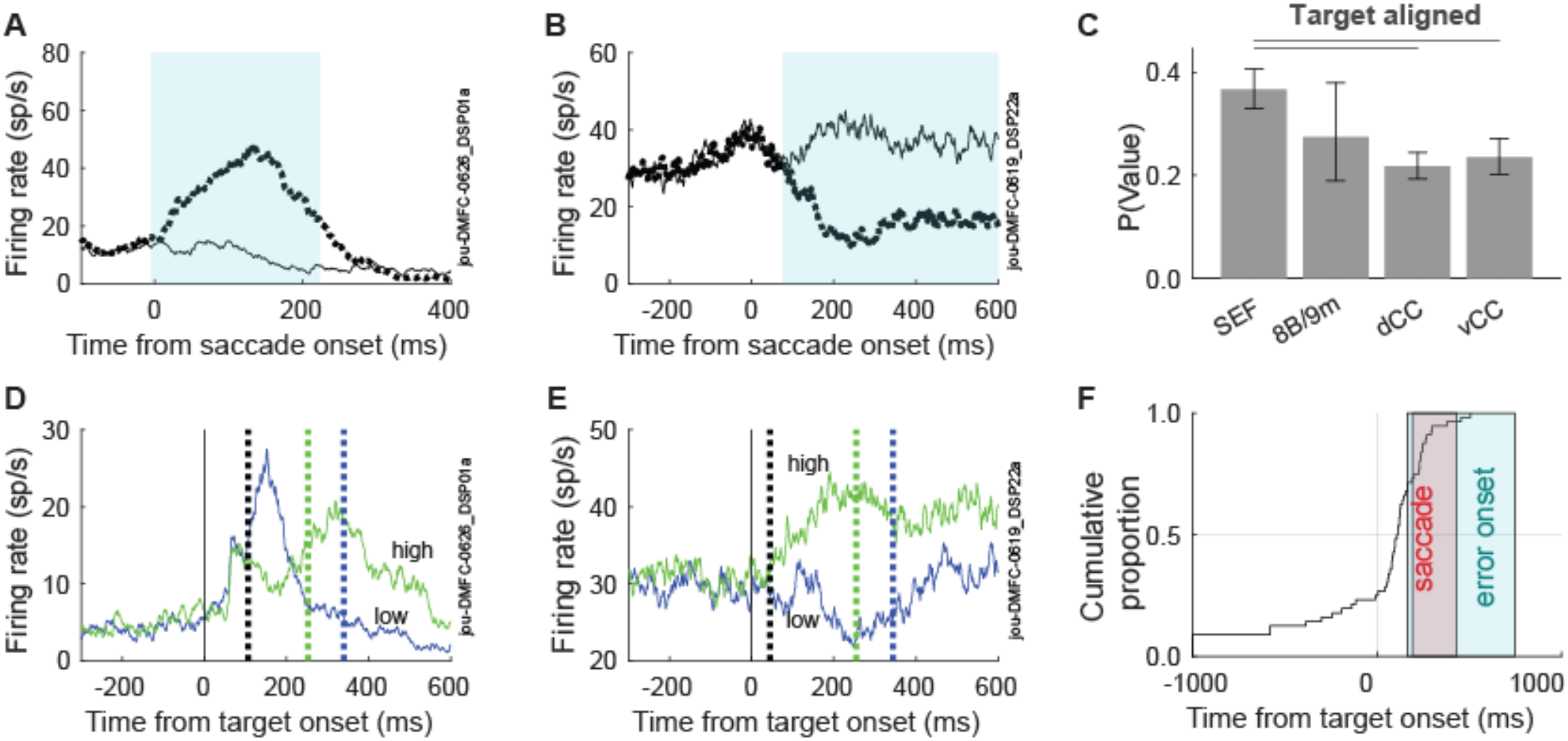
**A,B**) SDFs for correct and error trials for the example units in Fig. 3C. Cyan blocks indicate the detected error modulation. **C**) Proportion of units that have value modulations based on the permutation SDF differences aligned to target. **D,E**) SDFs for high and low reward correct trials aligned to target onset, with the detected value modulation onset (black dashed line) and mean RTs for high (green dashed line) and low (blue dashed line) indicated as well. **F**) Cumulative distribution of beginning of value-related modulation relative to target onset in SEF. Periods of when 95% of saccades occurred and the subsequent potential error modulation onset are depicted. When aligned to target, 50 of the 63 (79%) error-value units had detectable value modulations. Of these, 41 (82%) modulations started after the target appearance. These were all units that had saccade aligned modulations. Pre-target modulations are likely an artifact of RT-matching high and low reward trials, where it is the slowest of the fast trials that get matched with the fastest of the slow trials, likely revealing a difference in readiness state.

