## Supplementary figures and images for "Functional variation of error and value signals across frontal dorsomedial and cingulate cortex"

### Supp Fig 1

#### Supplementary Figure 1

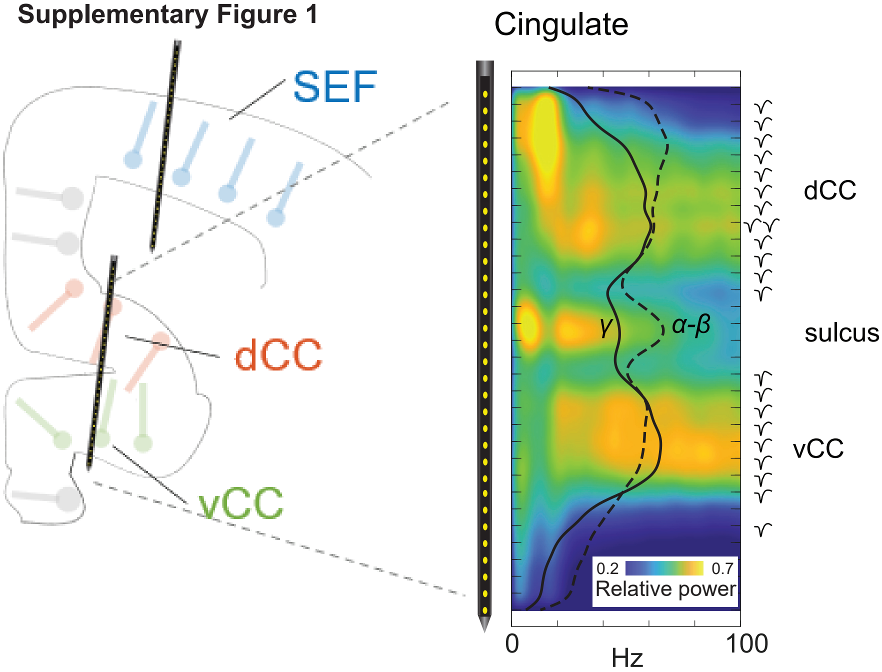

### Supp Fig 2

#### Supplementary Figure 2

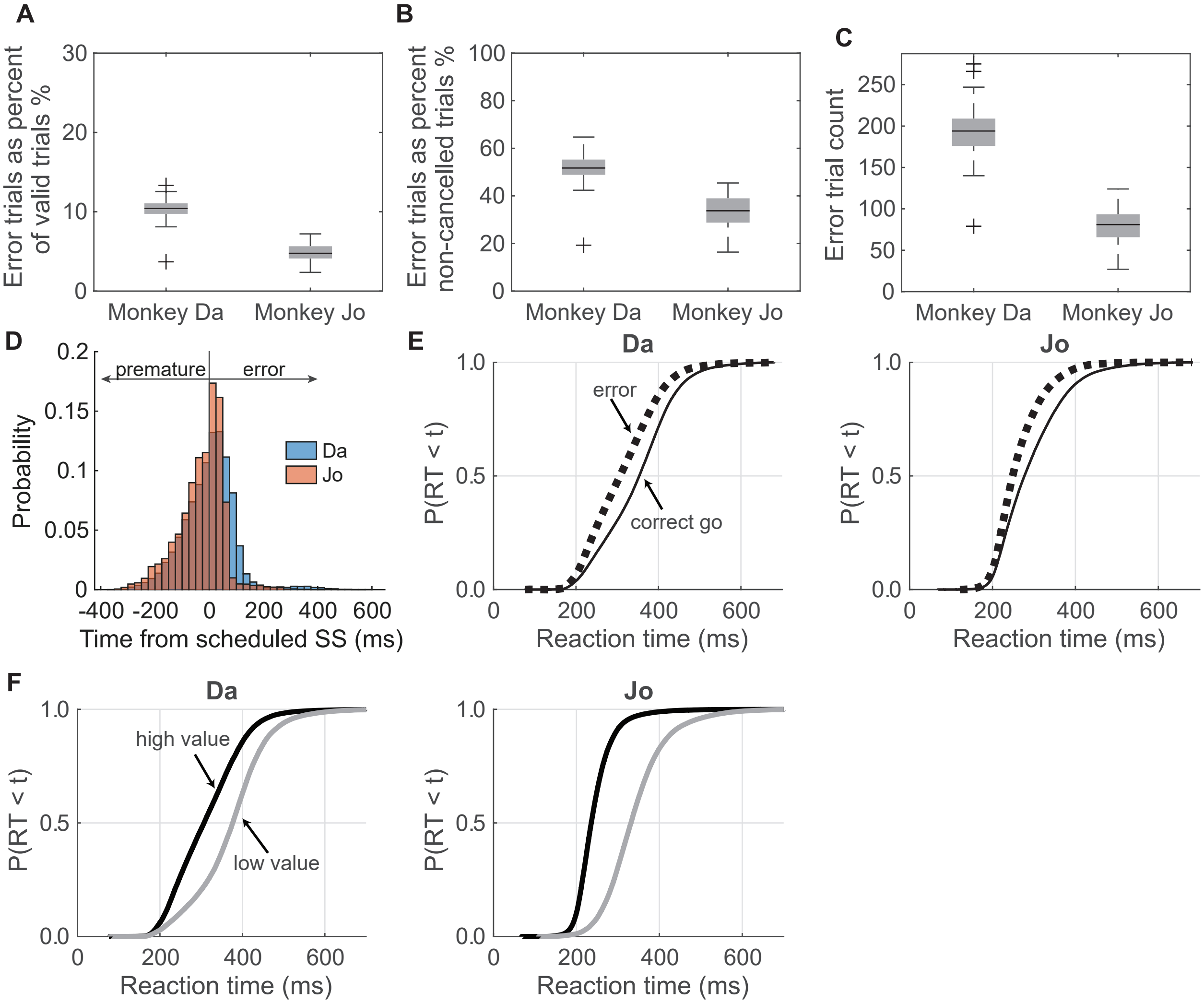

### Supp Fig 3

#### Supplementary Figure 3

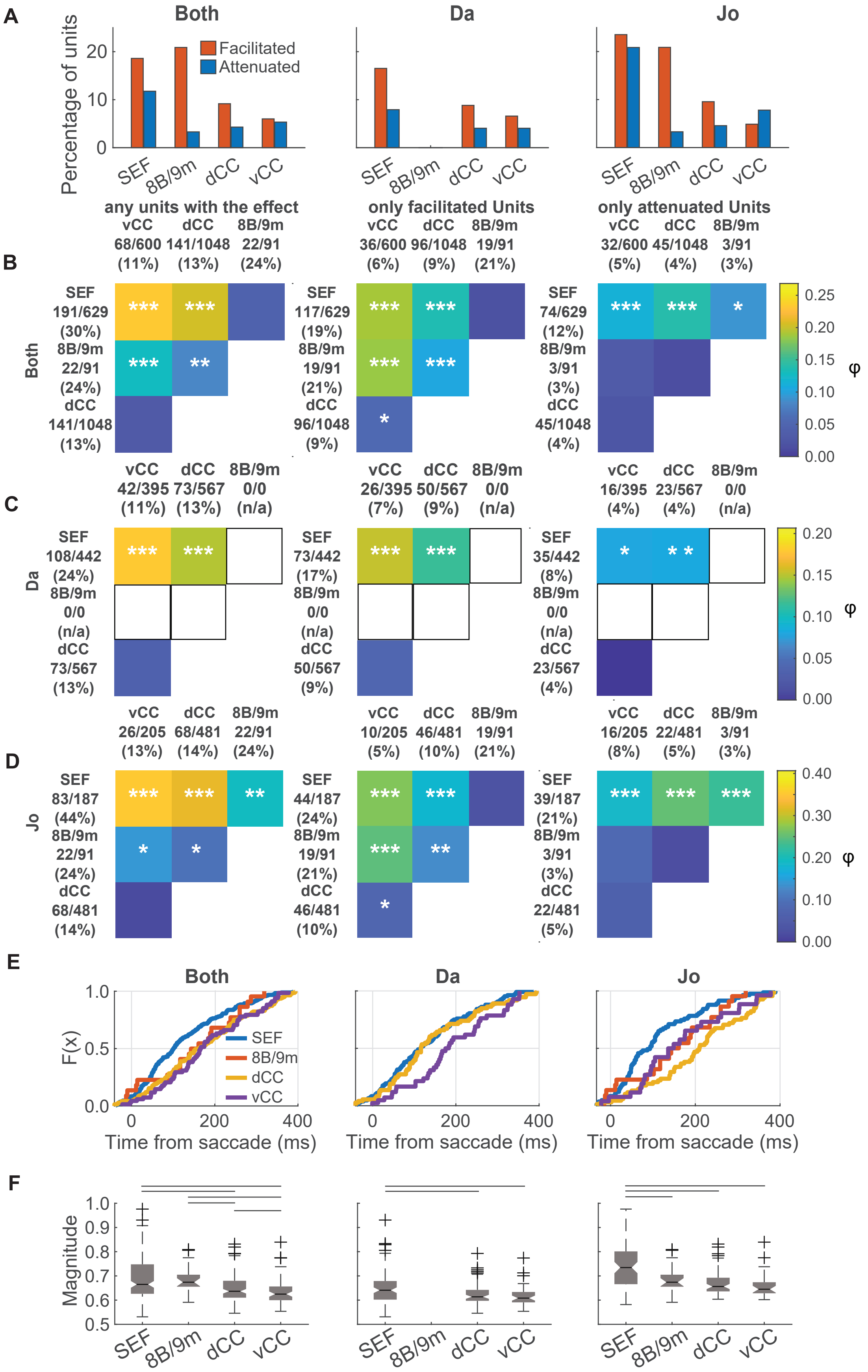

### Supp Fig 4

#### Supplementary Figure 4

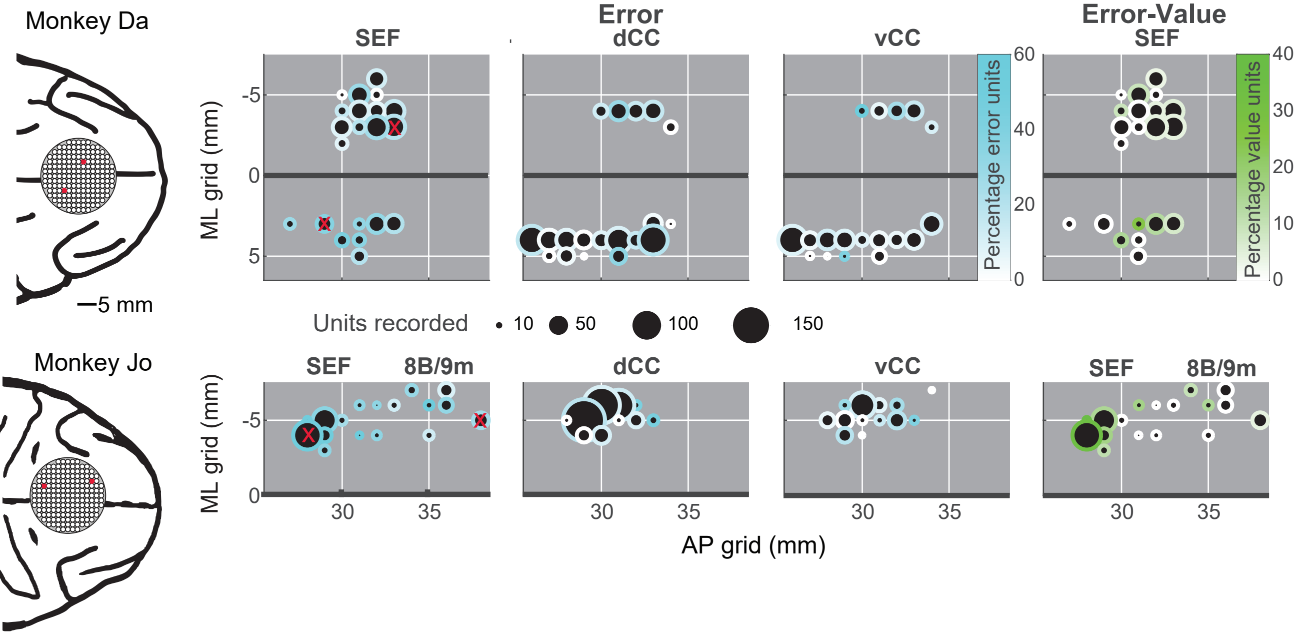

### Supp Fig 5

#### Supplementary Figure 5

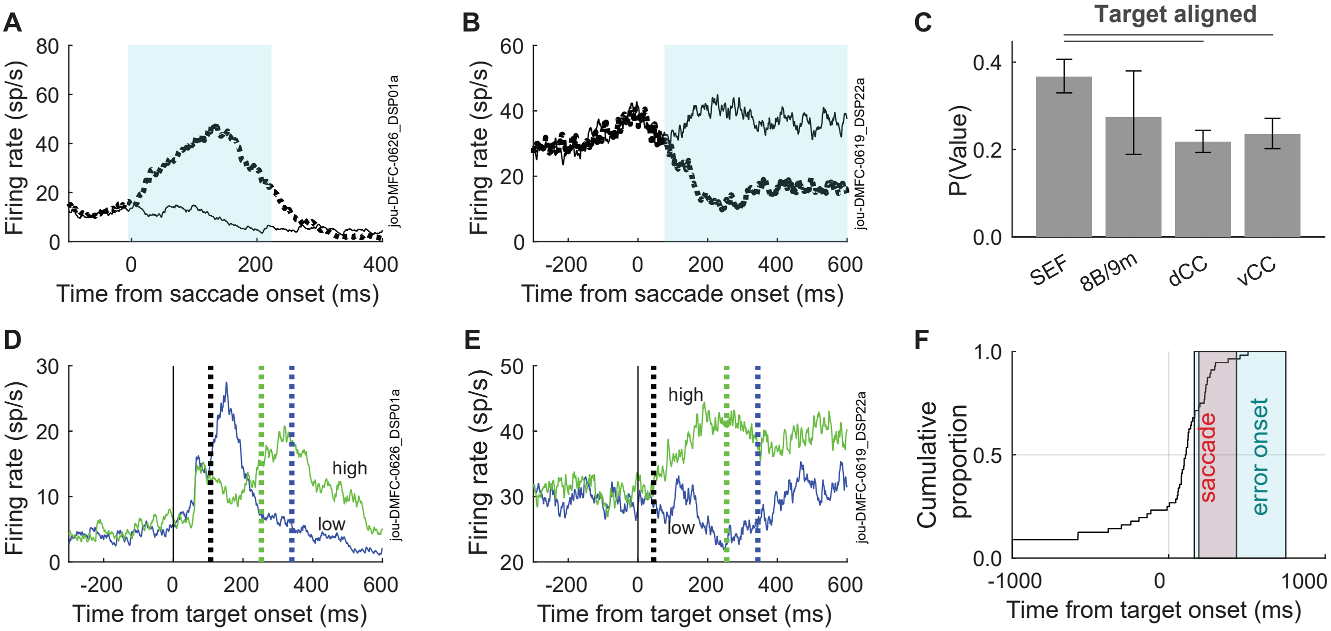
